# Modeling *EYS*-Associated Retinal Degeneration in Zebrafish

**DOI:** 10.64898/2026.12.16.774656

**Authors:** Egle Galdikaite-Braziene, Anna Larson, Cherrell Price, Emiline Henderson, Shisong Rong, Kinga M. Bujakowska

## Abstract

Mutations in *EYS* (Eyes Shut homolog) are among the most common causes of autosomal recessive inherited retinal degeneration (IRD), yet, progress in understanding disease mechanisms and developing genetic therapies has been hindered by the large size of the gene and the absence of a rodent ortholog. We therefore investigated disease pathophysiology in a zebrafish (*Danio rerio*) *eys* knockout model. Using CRISPR/Cas9-mediated genome editing, we established an *eys* mutant line carrying the c.3482_3509del frameshift variant, p. (Thr1161ProfsTer109), resulting in reduced *eys* transcript levels and undetectable Eys protein. The *eys*^⁻/⁻^ larvae exhibited impaired visual motor responses (VMR) at 5 days post-fertilization (dpf), followed by progressive retinal degeneration with localized thinning of the dorsal outer nuclear layer. Transmission electron microscopy revealed early disruption of cone outer-segment architecture, including disc membrane disorganization. Degeneration affected multiple cone subtypes, with UV cones most reduced. Dark rearing did not rescue the mutant visual phenotype. Eys deficiency altered the compartmentalization of Gnb3b in dark-adapted fish. These findings confirm that Eys is required for maintaining photoreceptor outer-segment architecture and photoreceptor survival, and that zebrafish is a valuable tool for investigating the mechanisms underlying *EYS*-associated retinal degeneration and testing of potential therapeutic interventions.

## Introduction

Pathogenic variants in *EYS* are a major cause of autosomal recessive inherited retinal degeneration (IRD) worldwide. *EYS* is the most common cause of autosomal recessive IRD in East Asian populations and one of the most frequent causes in Europe and North America [1–4]. *EYS*-IRD typically presents in the second or third decade with night blindness and peripheral vision loss, although some cases with the disease onset within the first decade have been reported [3,5]. *EYS* is exceptionally large; it occupies almost 2 Mb of chromosome 6q12, with 44 exons and a 9,495 bp coding sequence (NM_001292009.2) that encodes a 3165 amino acid protein containing 27 epidermal growth factor (EGF)-like domains and 5 laminin G–like domains [1,2,6] (Figure 1, A).

**Figure 1.**
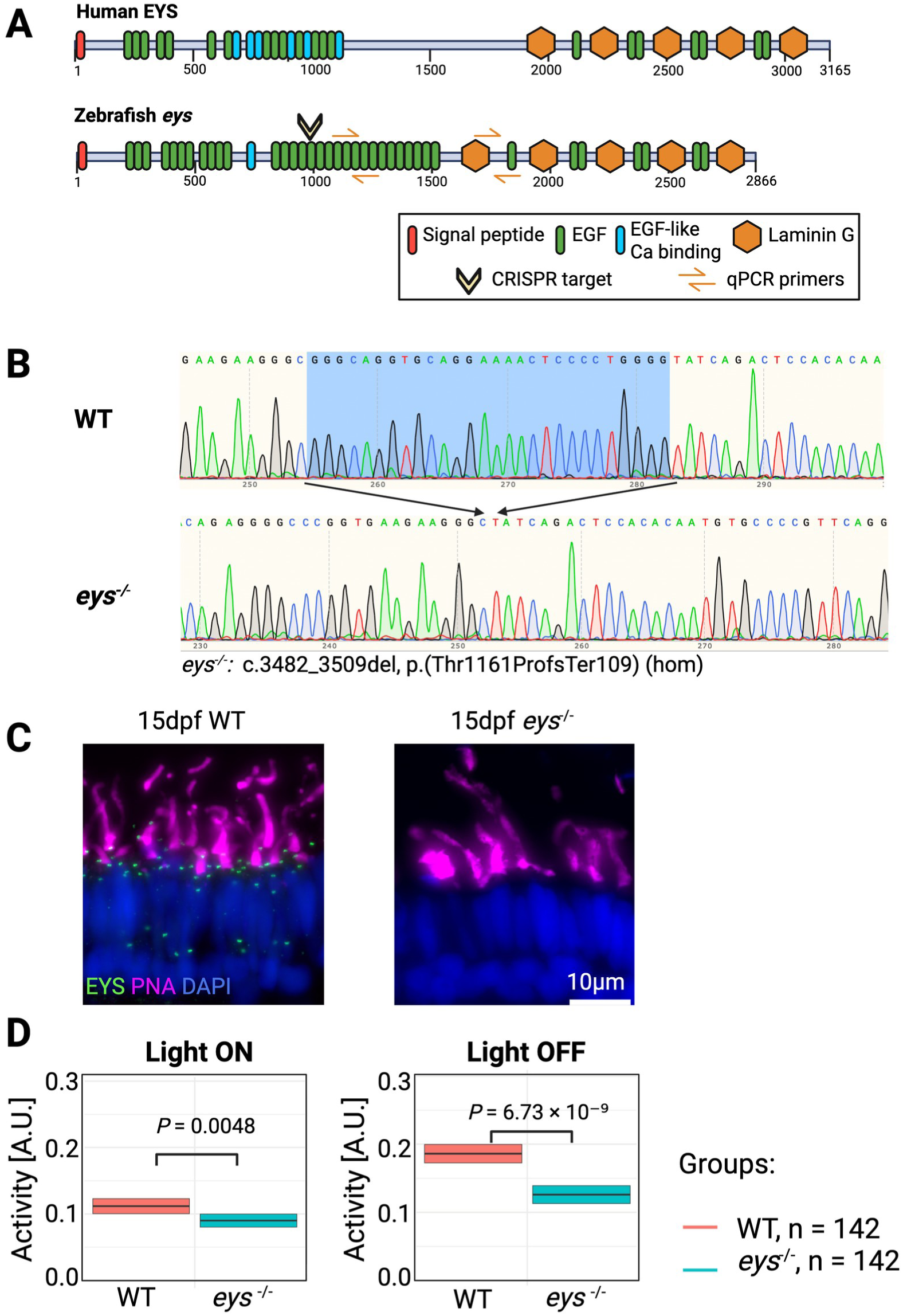
Molecular and functional validation of an *eys* knockout (*eys*^-/-^) zebrafish line. **(A)** Schematic comparison of the protein domain organization of human EYS and zebrafish eys. Domains are indicated as follows: EGF-like, epidermal growth factor domain; Laminin G, laminin A G-like domain. The downward arrow marks the CRISPR/Cas9 target site in zebrafish eys, and orange half-arrows indicate the locations of qPCR primer pairs. **(B)** Sanger sequencing chromatograms of genomic DNA from wild-type (WT) and *eys*^⁻/⁻^ zebrafish, demonstrating a 28-bp deletion in the mutant allele. **(C)** Immunofluorescence staining of retinas from 15 dpf WT and *eys*^⁻/⁻^ zebrafish. Eys protein is shown in green, peanut agglutinin (PNA) in magenta, and nuclei (DAPI) in blue. No detectable Eys signal is observed in *eys*^⁻/⁻^ retinas. **(D)** Visual Motor Response (VMR) of zebrafish larvae (n=142/group). Quantification of locomotor activity (arbitrary units, A.U.) of wild-type (WT; red) and *eys^⁻/⁻^* (blue) larvae immediately following a light transition at t = 1 s.

In *Drosophila* Eys is secreted into the interrhabdomeral space and is required to separate adjacent rhabdomeres to establish the open-rhabdom organization; in its absence, the rhabdomeres remain closed [7]. This points to a structural, extracellular role for Eys at the photoreceptor surface. How that role translates to vertebrates is unclear, because vertebrate photoreceptors are built differently: instead of microvillar rhabdomeres, they have modified primary cilia whose outer segments consist of stacked membrane discs that are continuously renewed. Addressing EYS function therefore requires a vertebrate model, yet rodent models lack a functional EYS ortholog, leaving a critical gap in vertebrate models of EYS-associated retinal degeneration [1,2,6].

Teleost fish offer an alternative vertebrate system for investigating the structural roles of retinal disease–associated proteins [6,8–11]. Zebrafish (*Danio rerio*) and medaka (*Oryzias latipes*) express *eys* orthologs with conserved domain architecture and photoreceptor-specific expression (Fig. 1. A) [6,11]. In these species, Eys localizes near the base of the cilium and the ciliary pocket. Its loss causes early visual deficits detectable by visual motor response (VMR) assays 5 days post-fertilization (dpf), followed by disruption of outer-segment architecture and photoreceptor degeneration [6,11–13]. Several studies have also reported defects in protein trafficking in *eys*-deficient photoreceptors [6,12,13]. Most recently, mislocalization of G protein-coupled receptor kinase 7 (Grk7) was linked to light-induced photoreceptor cell death in *eys*-deficient zebrafish and *EYS*-deficient retinal organoids [14]. Notably, the observed trafficking defect was selective, as other phototransduction proteins, including Grk1, Gnat2, recoverin, and arrestin, retained their normal localization [14]. Despite these studies, the primary function of EYS in vertebrate photoreceptors remains unresolved.

Although several zebrafish *eys* knock-out models have been reported [6,10–12,14], key questions remain. These include the earliest ultrastructural consequences of *eys* loss, the relative vulnerability of specific cone subtypes, and whether light modifies the disease phenotype. In this study, a new *eys* knockout zebrafish line was used to grade cone ultrastructural outer-segment defects quantitatively, measure the loss of each cone subtype, and to examine the light-dependent localization of cone transducin. We also examined whether environmental illumination modifies the disease phenotype in larval zebrafish, complementing recent work on light-induced phototoxicity in juvenile *eys*-deficient fish [14].

## Results

### Molecular and functional characterization of a novel *eys*^⁻/⁻^ zebrafish line

To generate a model of *EYS*-IRD, the zebrafish *eys* locus of a Tupfel long-fin (TL) line was targeted by CRISPR/Cas9-mediated genome editing, resulting in a mutant line carrying a frameshift c.3482_3509del, p.(Thr1161ProfsTer109) mutation (Fig. 1A,B, Supplementary Fig. 1). Experimental mutant and wild-type (WT) control lines were obtained from siblings of F2 generation crosses. Homozygous *eys* c.3482_3509del fish were viable and fertile and were used for subsequent analyses. Evaluation of eys transcript levels by RT-qPCR at 5 dpf revealed markedly reduced transcript abundance in homozygous mutant larvae, with residual *eys* expression of approximately 11% of WT levels using two primer pairs targeting regions downstream of the mutation (Supplementary Fig. 1C). Consistent with the predicted loss-of-function effect of the mutation, Eys protein was not detected in retinal sections from homozygous mutant fish (Fig. 1C). Therefore, the mutant line is hereafter referred to as the *eys* knockout line (*eys*^⁻/⁻^).

Visual function in *eys^−/−^* zebrafish at 5 days post-fertilization (dpf) was assessed using VMR assay, which measures a startle response to abrupt light changes [15]. The *eys^−/−^* larvae showed significantly decreased responses to both light-on (*P* = 0.0048) and light-off (*P* = 6.73 × 10⁻⁹) stimuli compared with WT controls (Fig. 1, D, Supplementary Fig. 1D). These results indicate that loss of eys impairs the ability to detect light changes, while baseline and sustained locomotor activity remain largely intact.

### *eys*^-/-^ zebrafish display early reduction in photoreceptor nuclei number and progressive retina thinning

Retinal morphology analysis did not reveal gross abnormalities in retinal lamination or cellular organization in *eys^⁻/⁻^* larvae compared with WT siblings at 8 dpf (Supplementary Fig. 2A). By 20 dpf, photoreceptor nuclei density in the dorsal retina was significantly reduced in *eys*^⁻/⁻^ fish compared with WT controls (WT: 33.40 ± 2.06; *eys*^⁻/⁻^: 26.95 ± 3.15 nuclei per 100 µm of ONL length; WT *n* = 4, *eys*^⁻/⁻^ *n* = 5; unpaired two-tailed Welch’s t-test, *P* = 0.0098; Fig. 2A,B).

**Figure 2.**
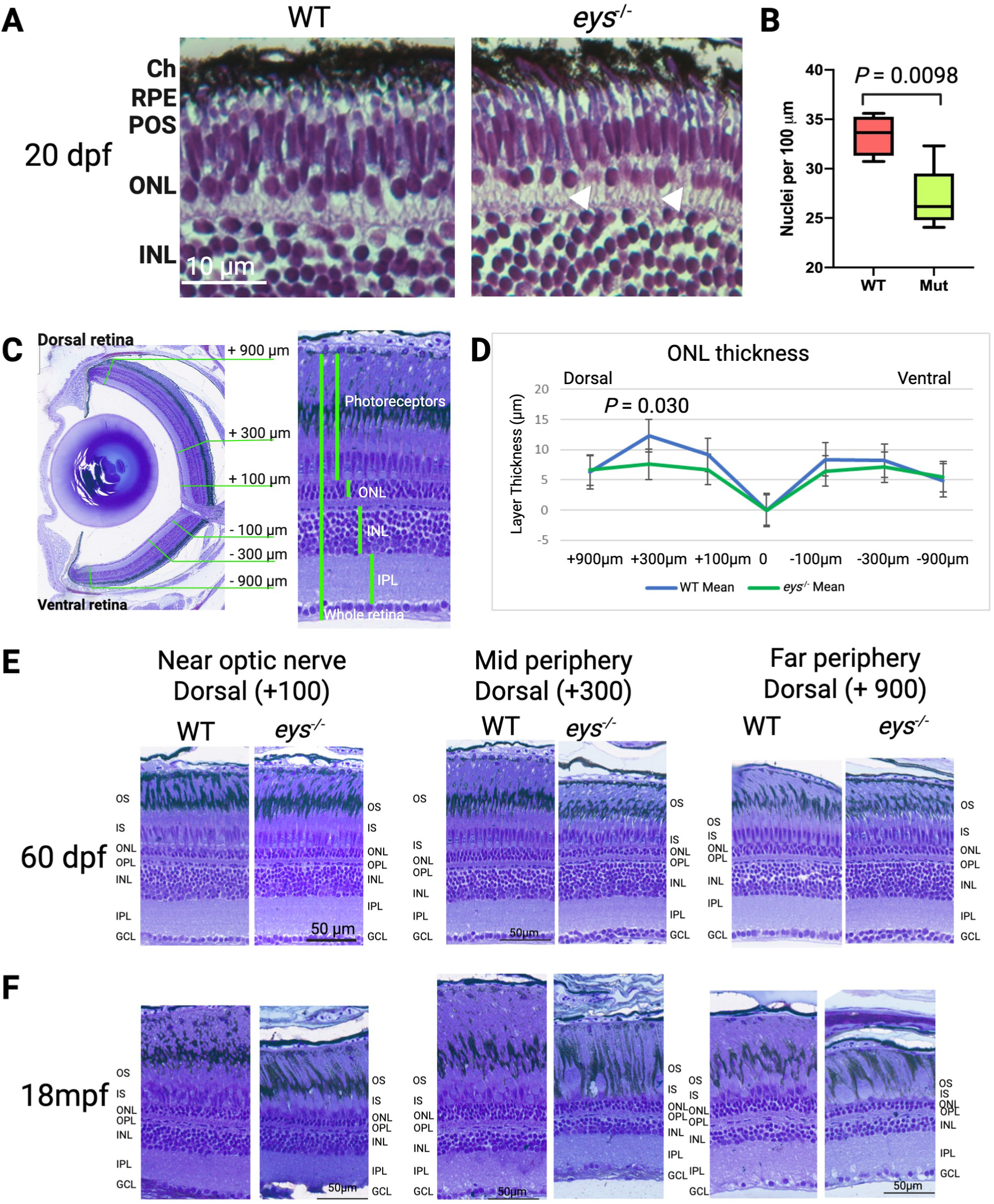
Histology analysis. (A) Representative retinal sections from WT and *eys*^⁻/⁻^ zebrafish at 20 dpf. *eys*^⁻/⁻^ retinas exhibit the earliest detectable signs of degeneration. White arrowheads indicate discontinuities within the outer nuclear layer (ONL), where Ch: choroid, RPE: retinal pigment epithelium, POS: photoreceptor outer segments, INL: inner nuclear layer. (B) Quantification of ONL nuclei at 20 dpf demonstrates a significant reduction in photoreceptor nuclei in *eys*^⁻/⁻^ retinas compared with WT. (C) Schematic illustrating the retinal locations used for morphometric analysis in 60 dpf zebrafish (left) and the retinal layers measured at each location (right). (D) Quantitative retinal morphometry revealed significant thinning of the ONL in the dorsal retina of *eys*^⁻/⁻^ zebrafish at 300 µm from the optic nerve head (WT: 12.32 µm; *eys*^⁻/⁻^: 7.59 µm; Holm-adjusted *P* = 0.030; WT, *n =* 3; *eys*^⁻/⁻^, *n =* 5; unpaired two-tailed Welch’s t-test with Holm correction for multiple comparisons). (E) Representative histological sections of the dorsal retina at 60 dpf showing pronounced ONL thinning in the dorsal mid-peripheral retina of *eys*^⁻/⁻^ fish. (F) Representative retinal sections at 18 mpf demonstrating advanced retinal degeneration throughout the *eys*^⁻/⁻^ retina.

Quantitative morphometric analysis at 60 dpf revealed localized ONL thinning in *eys*^⁻/⁻^ retinas (Fig. 2C–E). The most pronounced difference was observed at 300 µm in the dorsal retina, where ONL thickness was reduced from 12.32 µm in WT to 7.59 µm in *eys*^⁻/⁻^ fish, corresponding to a 4.73 µm (38.4%) reduction (Holm-adjusted *P* = 0.030). Although ONL thickness was also reduced at 100 µm dorsally (WT: 9.13 µm; *eys*^⁻/⁻^: 6.72 µm; 26.4% reduction), this difference was not significant after multiple hypothesis correction (Holm-adjusted *P* = 0.179). No significant differences were detected at the remaining dorsal or ventral positions (all Holm-adjusted *P* > 0.05).

No significant genotype-dependent differences were detected in PRL, INL, IPL, or total retinal thickness at any measured position after multiple hypothesis correction (Supplementary Fig. 2B; all Holm-adjusted *P* > 0.05). Together, these findings indicate that the most prominent morphometric change at 60 dpf was localized ONL thinning in the dorsal retina.

Histological examination at 18 months post-fertilization (mpf) revealed more advanced retinal degeneration (Fig. 2F) as previously reported by Lu et al 2017 [12], characterized by widespread thinning and disorganization of the layers throughout the retina.

### Loss of eys causes early disruption of cone outer-segment ultrastructure

Given the early functional visual phenotype in the *eys*^−/−^ fish, we assessed the photoreceptor ultrastructure with transmission electron microscopy (TEM) at 8 dpf. High-magnification images showed membrane dilations originating at the rims of the outer segment disc stacks of cones (Fig. 3A), which in some photoreceptors progressed into regions of membrane vesiculation along the periphery of the outer segment (Fig. 3B) or between adjacent disc lamellae (Fig. 3C). Minor localized membrane dilations and occasional discontinuities in disc organization were also observed in a subset of WT cones, suggesting that minor ultrastructural irregularities occur under physiological conditions.

**Figure 3.**
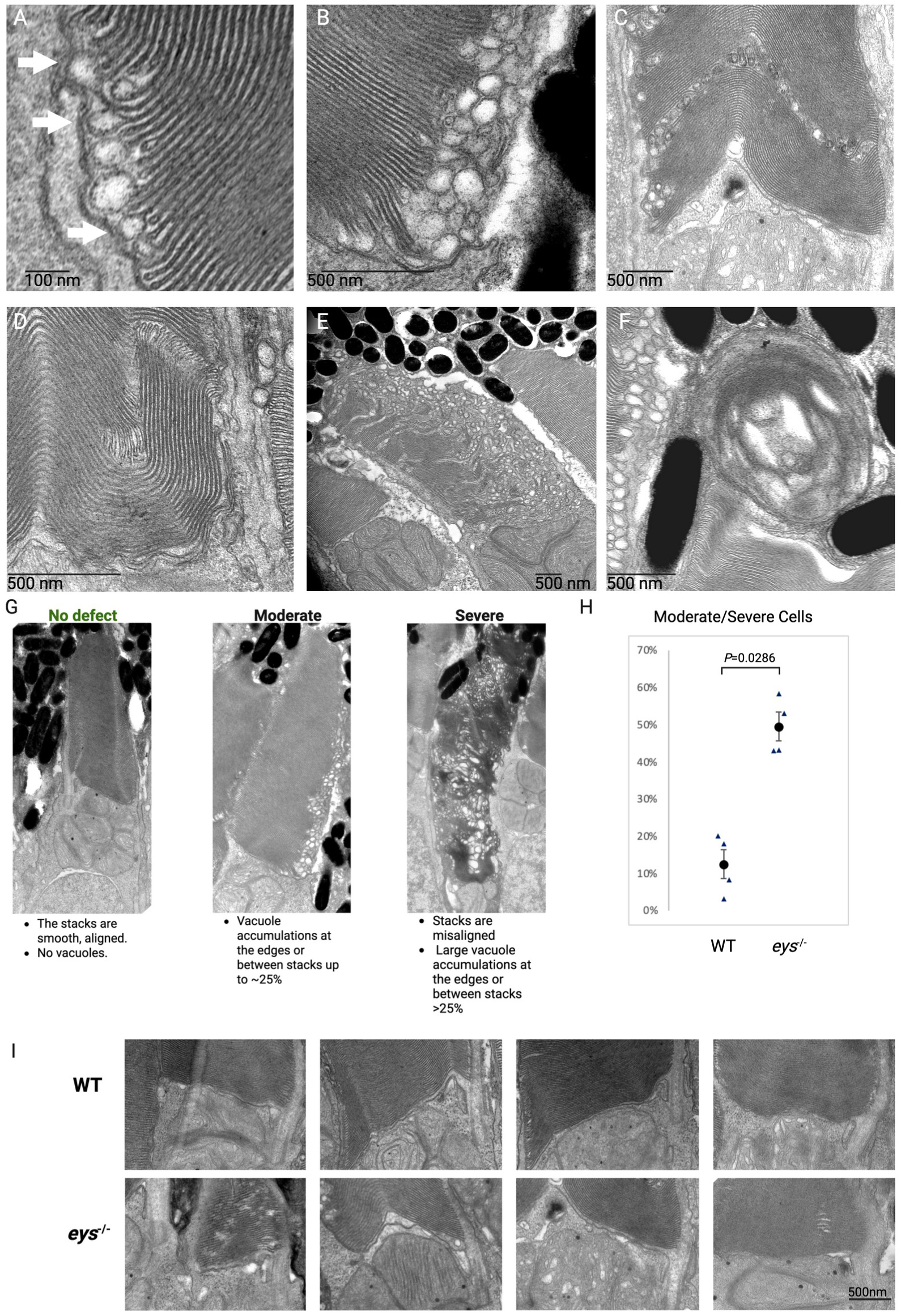
Ultrastructural defects in cone photoreceptor outer segments in *eys*^⁻/⁻^ zebrafish larvae. TEM was performed at 8 dpf to examine cone photoreceptor ultrastructure. **(A–C)** Representative high-magnification images from *eys*^⁻/⁻^ larvae showing early membrane abnormalities within cone outer segments. Membrane dilations and vesiculated membrane profiles originate at the margins of the disc stacks **(A)** and expand along the outer-segment periphery **(B)** or between adjacent disc lamellae **(C)**. Similar but infrequent membrane dilations and occasional discontinuities in disc organization were observed in a subset of WT cones, indicating that minor ultrastructural irregularities occur under physiological conditions. **(D–F)** Representative images illustrating progressively more severe outer-segment abnormalities in *eys*^⁻/⁻^ larvae, including abnormal folding and distortion of the lamellar disc stack **(D)**, extensive membrane vesiculation with disruption of normal disc organization **(E)**, and large membranous whorls accompanied by marked outer-segment dysmorphology **(F)**. Severely affected cones frequently exhibited disruption throughout most of the outer segment, consistent with compromised structural integrity. **(G)** Representative examples of the three ultrastructural categories used for scoring: no defect, moderate, and severe. Cone outer segments were classified according to the extent of membrane abnormalities and preservation of lamellar disc architecture. **(H)** Quantification of moderate-to-severe cone outer-segment abnormalities. Scoring was performed on masked images by three independent investigators. Eight eyes from four fish per genotype were analyzed, with TEM images independently scored by three investigators. For each fish, the proportion of cones classified as moderate or severe was calculated independently by each investigator and averaged across the three raters, yielding one value per biological replicate. *eys*^⁻/⁻^ larvae exhibited an approximately fourfold higher proportion of moderate-to-severe outer-segment abnormalities compared with WT controls (WT: 12.35 ± 3.99%; *eys*^⁻/⁻^: 49.41 ± 3.78%, mean ± SEM, *n* = 4 fish per genotype; exact two-sided Mann–Whitney test, U = 0, *P* = 0.0286). Individual points (triangles) represent individual fish. **(I)** Representative TEM images of the photoreceptor ciliary pocket in WT and *eys*^⁻/⁻^ zebrafish at 8 dpf. No consistent genotype-dependent alterations in ciliary-pocket morphology were observed. Representative sections illustrate variation in ciliary-pocket appearance associated with different planes of sectioning.

Cone photoreceptors from *eys*^⁻/⁻^ larvae exhibited further disruption of the outer-segment membrane architecture, including abnormal folding and distortion of the lamellae (Fig. 3D), loss of orderly disc organization (Fig. 3E), and widespread disruption of lamellar architecture, including large membranous whorls (Fig. 3F), often involving the majority of the outer segment and resulting in marked outer segment dysmorphology.

Based on these TEM observations, cone photoreceptor morphology was classified into three categories according to the severity of structural disruption: no defect, moderate, or severe (Fig. 3G). The proportion of cones exhibiting moderate-to-severe abnormalities was calculated independently for each fish by three masked investigators and averaged across raters. Moderate-to-severe abnormalities were approximately fourfold more frequent in *eys*^⁻/⁻^ cones than in WT controls (WT: 12.35 ± 3.99%; *eys*^⁻/⁻^: 49.41 ± 3.78%, mean ± SEM, *n* = 4 fish per genotype; exact two-sided Mann–Whitney test, U = 0, *P* = 0.0286; Fig. 3H).

Yu et al. (2016) previously reported alterations of the ciliary pocket in *eys*-deficient zebrafish. In our model, however, we did not detect consistent differences in ciliary-pocket morphology between WT and *eys*^⁻/⁻^ photoreceptors. Variation in the apparent size and shape of the ciliary pocket was observed in both genotypes and was related to the angle and plane of sectioning (Fig. 3I).

### Eys deficiency causes rhodopsin mislocalization and significant loss of cone photoreceptors at 60 dpf

To assess whether our *eys* mutant recapitulates the protein localization defects reported in other *eys* zebrafish models, we examined the distribution of rhodopsin, cone opsins, and Prph2 in 60 dpf retinas. Consistent with previous reports [6,12,13], rhodopsin was mislocalized in *eys*^⁻/⁻^ retinas, with ectopic signal detected in rod cell bodies, pedicles, and synaptic terminals rather than being restricted to the outer segments (Fig. 4A). In contrast, cone opsins and Prph2 retained their expected outer segment localization in mutant retinas, with no obvious mislocalization (Fig. 4B-C).

**Figure 4.**
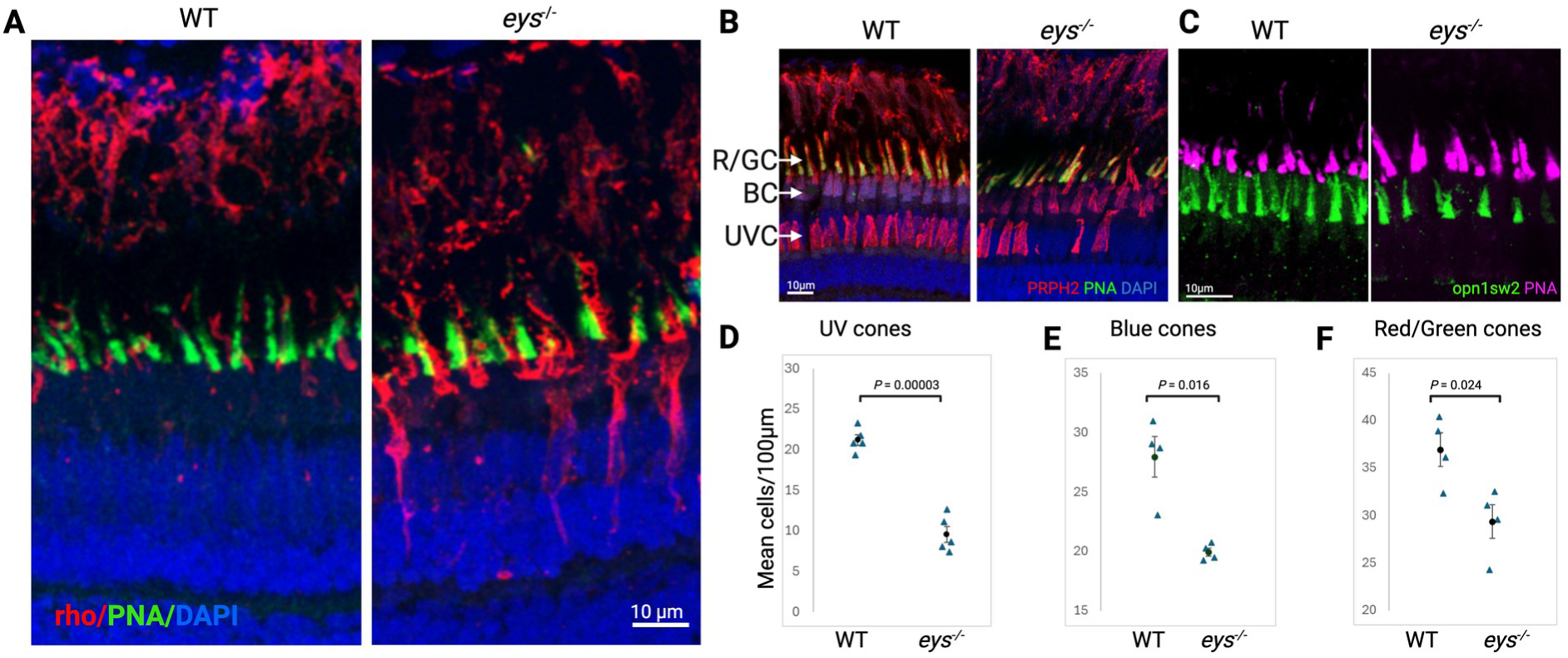
Rhodopsin mislocalization and cone loss in *eys*^⁻/⁻^ zebrafish. **(A)** Representative immunofluorescence images of WT and *eys*^⁻/⁻^ retinas at 60 dpf stained for rhodopsin (Rho). In WT retinas, Rho was predominantly localized to rod outer segments, whereas in *eys*^⁻/⁻^ retinas, additional Rho immunoreactivity was detected in rod cell bodies, pedicles, and synaptic terminals, indicating rhodopsin mislocalization. **(B)** Representative immunofluorescence images illustrating cone subtype identification. Peripherin-2 (Prph2) labels photoreceptor outer segments, whereas peanut agglutinin (PNA) labels the outer segment of one member of each red/green double-cone pair (R/GC). Blue cones (BC) were distinguished by their characteristic position immediately basal to the red/green cones, whereas UV cones (UVC) were identified by Prph2 staining and their position within the most basal cone layer. **(C)** Representative immunofluorescence images used for cone quantification. PNA labels one member of each red/green double-cone pair, whereas anti-Opn1sw2 specifically labels blue cones. **(D–F)** Quantification of UV cone (**D**), blue cone (**E**), and PNA-positive red/green double-cone (**F**) densities in WT and *eys*^⁻/⁻^ retinas at 60 dpf. Cone densities were normalized to retinal length and expressed as cells per 100 µm. Significant reductions were detected in UV cones (WT, *n* = 5; *eys*^⁻/⁻^, *n* = 5; *P* = 0.00003), blue cones (WT, *n =* 4; *eys*^⁻/⁻^, *n* = 4; *P* = 0.016), and PNA-positive red/green double cones (WT, *n* = 4; *eys*^⁻/⁻^, *n* = 4; *P* = 0.024). Data are presented as mean ± SEM. Individual fish were considered biological replicates. Statistical significance was assessed using unpaired, two-tailed Welch’s *t*-tests.

To determine whether the early outer-segment abnormalities observed by TEM at 8 dpf were followed by photoreceptor loss, cone densities were quantified in WT and *eys*^⁻/⁻^ retinas at 60 dpf. UV cones, identified by Prph2 staining and their characteristic position within the retina (Fig. 4B), exhibited the greatest reduction in *eys*^⁻/⁻^ retinas. Following normalization to retinal length, UV cone density was reduced by 55% compared with WT (WT: 21.23 ± 0.66; *eys*^⁻/⁻^: 9.62 ± 0.99 cells per 100 µm; mean ± SEM; *n* = 5 fish per genotype; *P* = 0.00003; Fig. 4D).

Blue cones, identified by Opn1sw2 immunostaining (Fig. 4C), also exhibited a significant reduction in density, decreasing by 29% in *eys*^⁻/⁻^ retinas compared with WT (WT: 27.95 ± 1.71; *eys*^⁻/⁻^: 19.96 ± 0.35 cells per 100 µm; mean ± SEM; *n* = 4 fish per genotype; *P* = 0.016; Fig. 4E). Similarly, the density of PNA-positive red/green double cones was reduced by 21% in *eys*^⁻/⁻^ retinas compared with WT (WT: 36.96 ± 1.77; *eys*^⁻/⁻^: 29.38 ± 1.79 cells per 100 µm; mean ± SEM; *n* = 4 fish per genotype; *P* = 0.024; Fig. 4F). Statistical comparisons were performed using unpaired, two-tailed Welch’s *t*-tests.

Our findings demonstrate that loss of Eys results in degeneration of multiple cone subtypes, with UV cones exhibiting the greatest susceptibility. Combined with the early ultrastructural defects detected by TEM, these results indicate that outer-segment disruption precedes progressive cone photoreceptor loss.

### Light-dependent translocation of the cone transducin subunit Gnb3b is affected by the lack of *eys*

Recent work suggested aberrant translocation of phototransduction proteins in *eys*-deficient retinas in response to light/dark adaptation [12,14]. To determine whether loss of eys affects dark/light adaptation in zebrafish, juvenile 65 dpf WT and *eys*^⁻/⁻^ fish were dark-adapted overnight, after which a subset was exposed to room light (90 lux) for 30 minutes while the remaining animals were maintained in darkness.

Before examining light-dependent protein translocation, we confirmed that the light change-induced retinomotor response was intact in both genotypes. Retinomotor response is an adaptation of the zebrafish retina involving the migration of rod and cone outer segments and retinal pigment epithelium (RPE) melanosomes in response to light or darkness (Fig. 5A). WT and *eys^-/-^* retinas showed the expected patterns in light- and dark-adapted conditions, with no apparent differences (Fig. 5 B,C).

**Figure 5.**
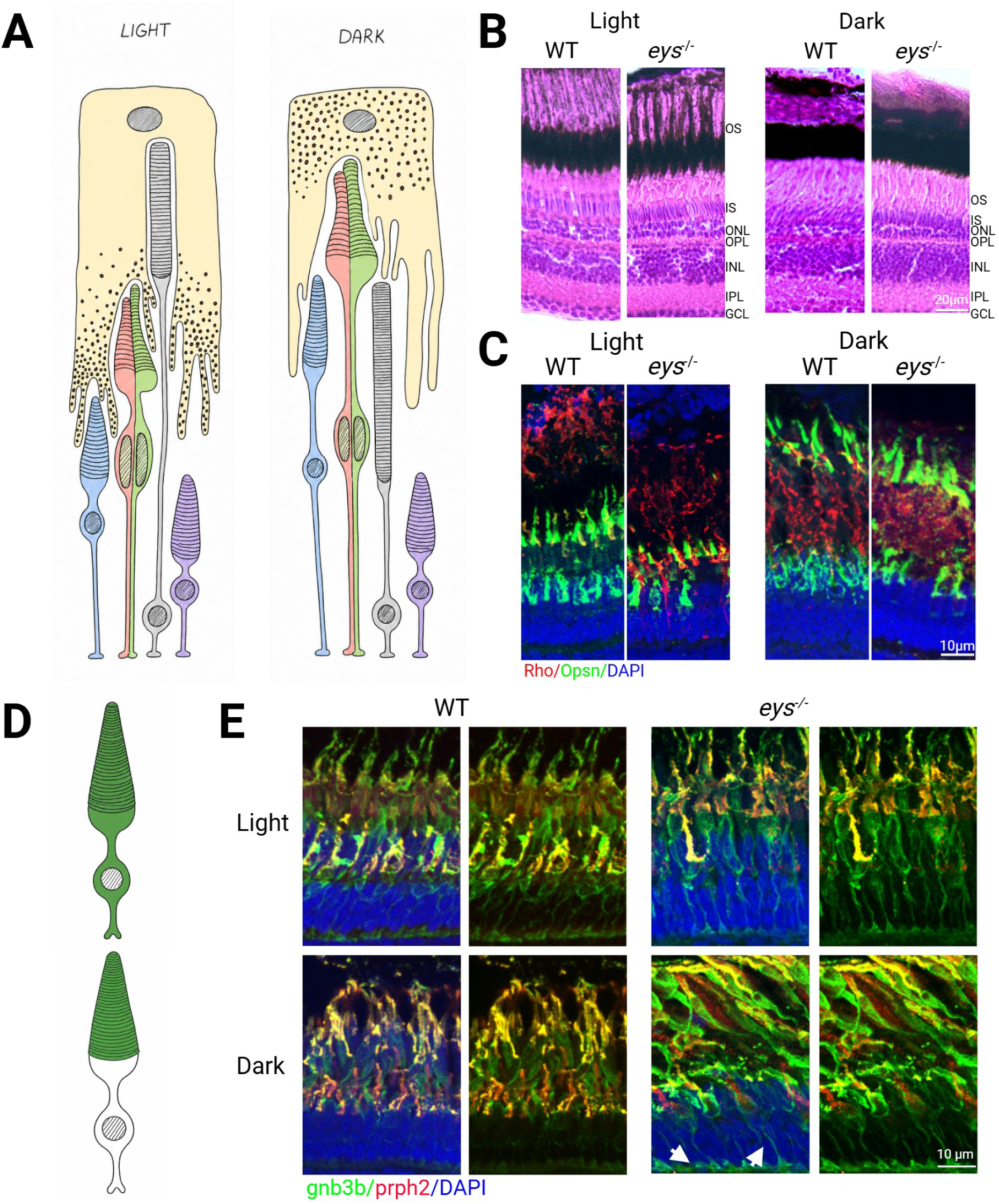
Retinomotor responses are preserved, whereas light-dependent Gnb3b compartmentalization is impaired in 65 dpf *eys*^-/-^ zebrafish. **(A)** Schematic representation of photoreceptor organization in light- (left) and dark-adapted (right) zebrafish retinas. In the light, retinal pigment epithelium (RPE) microvilli (yellow) containing melanosomes (black) surround the photoreceptor outer segments, whereas in the dark melanosomes retract toward the RPE cell body. Rod photoreceptors (gray) extend their outer segments beyond all cone outer segments in the light and retract between the UV and the remaining cone outer segments in the dark. Red/green double-cone outer segments remain apical to blue cone outer segments under both lighting conditions. UV cone outer segments (purple) remain stationary during dark adaptation. **(B)** Representative histological sections of light- and dark-adapted WT and *eys*^-/-^ zebrafish retinas demonstrating retinomotor movements of photoreceptors and RPE melanosomes. **(C)** Representative immunofluorescence images of WT and *eys*^-/-^ zebrafish retinas confirming retinomotor movements. Rod outer segments (red) extend beyond cone outer segments in the light and retract between the stationary UV cones and the remaining cone photoreceptors in the dark. Cone opsins (Opsn) were stained using three antibodies generated in Rabbit: anti-Opn1sw2, opn1mw2, and opn1sw1 in one staining. **(D)** Schematic representation of light-dependent localization of cone transducin. In light-adapted retinas (top), cone transducin is distributed throughout the photoreceptor, including the outer segment, cell body, and pedicle, whereas in dark-adapted retinas (bottom) it accumulates predominantly in the outer segments. **(E)** Representative immunofluorescence images of WT and *eys*^-/-^ zebrafish retinas stained for the cone transducin β-subunit Gnb3b following light and dark adaptation. In WT retinas, Gnb3b exhibited the expected light-dependent localization, being distributed throughout the photoreceptor in the light and accumulating in the outer segments in the dark. In contrast, in *eys*^-/-^ retinas, Gnb3b remained localized to photoreceptor cell bodies, pedicles, and synaptic terminals under dark-adapted conditions (white arrows), Prph2 (red) was used to counterstain outer segments.

We next examined the localization of the cone transducin α-subunit Gnat2 and β-subunit Gnb3b under light and dark adaptation conditions. In WT fish, the Gnat2 and Gnb3b proteins were detected throughout the photoreceptors in light, and in darkness, they accumulated in the outer segments (Supplementary Fig. 3A-B, Fig 5D). In *eys^-/-^* retinas, the Gnat2 localization remained the same as in the WT controls (Supplementary Fig. 3A-B), however Gnb3b localization was selectively altered in the dark-adapted *eys*^⁻/⁻^ retinas, where it remained detectable within the inner segments, cone cell bodies, pedicles, and synaptic terminals (Fig. 5E). Gnb3b distribution appeared comparable between WT and mutant retinas in the light condition. These findings indicate that the eys deficiency does not broadly disrupt the localization of cone phototransduction proteins but selectively affects certain proteins, such as Gnb3b.

### Dark rearing fails to rescue the reduced visual response of *eys*^−/−^ zebrafish

A recent study by Otsuka et al. (2024) demonstrated that eys-deficient zebrafish exhibit enhanced susceptibility to light-induced retinal degeneration, accompanied by Grk7 mislocalization, cone-dominant photoreceptor loss, and disruption of outer-segment ultrastructure following acute bright-light exposure [14]. To determine whether environmental illumination influences the phenotype of the *eys*^−/−^ zebrafish, larvae were reared under standard light (90 lux), bright light (2,900 lux), or dark conditions before VMR analysis and histological examination (Fig.6A).

**Figure 6.**
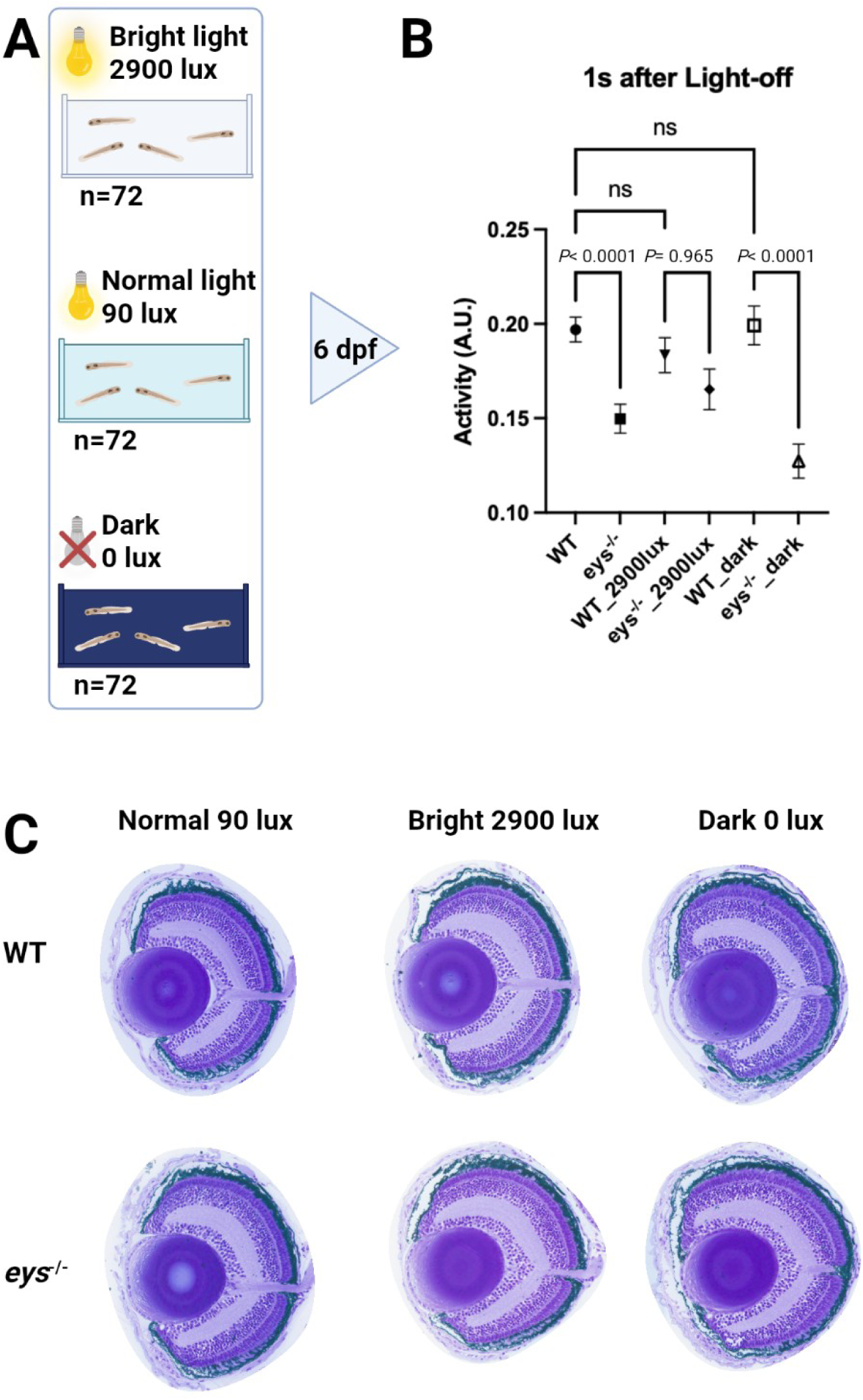
Dark rearing fails to rescue the reduced visual response of *eys*^⁻/⁻^ zebrafish. **(A)** Schematic representation of the experimental design. WT and *eys*^⁻/⁻^ larvae were reared under standard light (90 lux), bright light (2,900 lux), or darkness before visual motor response (VMR) analysis and histological examination (*n =* 72 larvae per genotype per condition). **(B)** Light-off VMR measured 1 s after the light-to-dark transition in WT and *eys*^⁻/⁻^ larvae under the three rearing conditions. Under standard lighting, *eys*^⁻/⁻^ larvae exhibited a significantly reduced response compared with WT larvae (*P* < 0.0001). After bright-light rearing, no significant difference was detected between the two genotypes (*P* = 0.965). Dark-reared *eys*^⁻/⁻^ larvae showed a significantly reduced response compared with dark-reared WT larvae (*P* < 0.0001). Neither bright-light nor dark rearing significantly altered the response within either genotype relative to the corresponding standard-light group (WT standard vs. bright, *P* = 0.8786; WT standard vs. dark, *P* = 0.9999; *eys*^⁻/⁻^ standard vs. bright, *P* = 0.8005; *eys*^⁻/⁻^ standard vs. dark, *P* = 0.4438). Statistical comparisons were performed using one-way ANOVA followed by Tukey’s multiple-comparisons test; reported *P* values are adjusted for multiple comparisons. **(C)** Representative retinal sections from WT and *eys*^⁻/⁻^ larvae at 6 dpf following rearing under standard-light, bright-light, or dark conditions. No overt differences in retinal lamination or overall retinal morphology were observed among the lighting conditions.

Under standard lighting conditions, *eys*^−/−^ larvae exhibited a significantly reduced light-off response compared with WT larvae (*P* < 0.0001; Fig. 6B). Bright-light rearing eliminated the significant difference between WT and mutant groups (*P* = 0.965). Dark rearing did not rescue the mutant phenotype: dark-reared *eys*^−/−^ larvae continued to exhibit a significantly lower VMR response than dark-reared WT larvae (*P* < 0.0001). However, neither bright-light nor dark rearing significantly altered the light-off response within either genotype relative to the corresponding normally reared group (all *P* > 0.05). Thus, although dark-reared mutants showed the lowest numerical response, the difference relative to normally reared mutants was not statistically significant.

Histological examination of retinal sections at 6 dpf revealed no obvious differences in retinal lamination or overall morphology among lighting conditions in either genotype (Fig. 6C). Therefore, unlike the light-induced structural degeneration reported by Otsuka et al. in juvenile zebrafish, prolonged rearing under altered illumination did not produce overt retinal abnormalities or significantly modify the behavioral phenotype in larval zebrafish.

## Discussion

In this study, we generated a novel *eys* loss-of-function zebrafish model to investigate the role of eys in photoreceptor development and visual function. The *eys*^⁻/⁻^ fish displayed early impairment of visual function and retinal changes consistent with previous studies [6,11,12]. Ultrastructural analyses revealed early defects in the cone outer segments, observable at 8 dpf, which were followed by cone photoreceptor loss, most significantly affecting UV cones, as revealed by immunohistochemistry at 60 dpf. To our knowledge, this is the first study to quantify cone outer-segment defects in *eys*-deficient zebrafish in a masked manner and to measure loss of each cone subtype.

The *eys*^⁻/⁻^ larvae at 8dpf exhibited a marked increase in moderate and severe abnormalities of the cone photoreceptor outer segments, detected several weeks before significant ONL thinning, indicating that the disruption of cone outer-segment architecture is an early consequence of Eys deficiency. We have not observed ultrastructural changes to the rod outer segments at this early time point, most likely due to a later maturation of rods [16]. Outer-segment disorganization and accumulation of vesicular and membranous structures have also been described in other *eys*-deficient zebrafish and medaka [11–13], and across these models structural defects consistently precede photoreceptor loss, supporting a conserved role for Eys in maintaining outer-segment integrity. Comparable outer segment abnormalities occur in animal models lacking other proteins required for outer-segment morphogenesis, including PRPH2 [17]; PROM1 [18,19], WASF3 [20], and INPP5E [21].

*EYS* is a large protein containing multiple EGF-like and laminin G domains, and the vertebrate ortholog of Drosophila eyes shut/spacemaker, a secreted proteoglycan that separates photoreceptor rhabdomeres [7,22]. In vertebrates it localizes near the transition zone of the photoreceptor cilium, where newly synthesized membrane proteins and lipids enter the outer segment [6,11] and in primates it is also prominent in the cone outer segments [11]. Loss of eys in zebrafish has been reported to disrupt the periciliary pocket, suggesting that EYS maintains the structural integrity of the periciliary space, analogous to its role as a spacer in Drosophila [11]. However, in the present study, we have not observed consistent differences in periciliary pocket formation in the *eys*-deficient fish. An extracellular role is further supported by the dependence of eys localization on matriglycan moieties of O-mannosyl glycans [23] and by the disruption of F-actin organization and deterioration of calyceal processes in *eys*-deficient zebrafish [12].

Consistent with the early ultrastructural abnormalities of photoreceptor outer segments, retinal histology revealed progressive degeneration of the photoreceptor layer, characterized by preferential thinning of the dorsal ONL, a regional susceptibility to degeneration that has been reported before in other zebrafish models [24–26]. Cone photoreceptors appeared to be more susceptible to degeneration than rods in the *eys*^⁻/⁻^ retinas, with UV cones exhibiting the greatest reduction at 60 dpf, followed by blue cones and red/green double cones. Whether the preferential loss of UV cones in eys⁻/⁻ retinas contributes to the dorsal pattern, or whether the dorsal retina is generally more vulnerable regardless of cone subtype composition, remains to be determined.

Previous studies reported mislocalization of various outer segment proteins in *eys*-deficient photoreceptors, including rhodopsin, UV, green, and red cone opsins, Prph2 and Gnb3, which accumulated in inner segments or synaptic terminals [6,12–14]. As in other studies, we detected rhodopsin mislocalization to photoreceptor cell bodies at 60 dpf, despite not observing rod degeneration at this time point. Rhodopsin mislocalization may indicate very early signs of degeneration of individual rods or delayed rod maturation, as rhodopsin trafficking may be at least partially dependent on eys. Contrary to reports in zebrafish by Lu et al. (2017) [12] and in medaka by Sato et al. (2023) [13], who described mislocalization of cone opsins and Prph2 in eys-deficient photoreceptors, we did not observe mislocalization of cone opsins or Prph2 in our mutant fish, despite obvious cone degeneration. This discrepancy may reflect differences in the disease stage (60 days in the present study vs 10 days reported by Lu et al.), species (zebrafish vs. medaka reported by Sato et al.), or antibody specificities used across studies.

When investigating the localization of the alpha and beta subunits of the cone transducin (Gnat2 and Gnb3b) in light- and dark-adapted fish, we observed that in light-adapted wild-type cones, both Gnat2 and Gnb3b were distributed throughout the photoreceptor cell body, rather than being retained in the outer segment as previously reported [27,28]. In dark-adapted wild-type cones, both subunits returned to an outer-segment-predominant distribution. In eys^⁻/⁻^ cones, the light-adapted distribution was similar to wild-type, but in the dark, Gnat2 returned to the outer segment normally while Gnb3b failed to do so. This suggests that loss of eys selectively impairs the dark-adapted return of Gnb3b to the cone outer segment.

Transducin translocation has been studied primarily in rods, where the subunits translocate to the inner segment by diffusion after activation [28], but require cytoskeleton-based active transport through the connecting cilium to return during dark adaptation [29]. Given the F-actin disruption reported in *eys*-deficient photoreceptors [12], impaired cytoskeleton-dependent transport could contribute to the selective failure of Gnb3b to return; the pronounced cone outer-segment abnormalities may also reduce outer-segment membrane retention. Gnb3b mislocalization has been reported in 5-month-old *eys* knockout zebrafish [12] and Otsuka et al. found selective Grk7 mislocalization with preserved Grk1, Gnat2, and arrestin localization in EYS-deficient zebrafish and human organoids [14]. Together, these independent findings suggest that loss of EYS affects specific outer-segment proteins rather than general photoreceptor compartmentalization.

Recent work by Otsuka et al. (2024) demonstrated that eys-deficient zebrafish and human retinal organoids are more susceptible to acute bright light, resulting in cone-dominant degeneration, which was largely prevented by dark adaptation. In that model, Grk7 mislocalization impaired opsin deactivation, leading to excessive phototransduction activation, accumulation of reactive oxygen species, and light-induced apoptosis [14]. In our larvae, neither constant bright light nor constant darkness until 6 dpf significantly altered visual function in *eys*^⁻/⁻^ larvae. The two findings are not incompatible: Otsuka et al. assessed acute phototoxic injury in juvenile fish (3 mpf), whereas our study evaluated baseline visual function in larvae (6 dpf) under chronic rearing conditions.

The persistence of the VMR deficit under dark rearing suggests that the functional impairment is constitutive rather than light-driven. Our finding that Gnb3b fails to return fully to the cone outer segment in the dark raises the possibility that the cone cascade is partially depleted of its βγ subunit, although this was assessed in juveniles rather than larvae. Dark rearing may additionally delay retinal maturation and light sensitivity [30,31], which would not favor recovery of function in larvae whose outer segments are already abnormal.

In summary, our study demonstrates that loss of eys in zebrafish causes early disruption of cone outer-segment architecture that precedes photoreceptor cell loss, with UV cones showing particular vulnerability. The ultrastructural defects are accompanied by a selective impairment of Gnb3b trafficking to the outer segment in the dark, while Gnat2 localization remains unaffected. Our *eys*^⁻/⁻^ zebrafish model exhibits photoreceptor degeneration and early outer-segment abnormalities, providing a valuable platform for investigating the molecular role of Eys in photoreceptor maintenance and for evaluating potential therapeutic strategies, including gene augmentation approaches. However, whereas EYS-associated retinal disease in patients typically presents as rod-cone dystrophy with predominant early rod involvement, the zebrafish model exhibits prominent cone pathology, including early cone outer-segment abnormalities and cone loss. This difference in photoreceptor vulnerability represents an important translational limitation of the model and should be considered when extrapolating findings to human EYS-associated disease.

## Materials and Methods

### Eys knockout zebrafish

A stable *eys* loss-of-function zebrafish line was generated using CRISPR/Cas9 genome editing in the Tüpfel long-fin (TL) background (ZIRC). A previously published sgRNA targeting exon 20 of *eys* (5′-GTGCAGGAAAACTCCCCTG-3′) [6] was used. Zebrafish embryos were collected within 10 min of the onset of spawning to ensure injection at the one-cell stage. The sgRNA and Cas9 protein (EnGen Spy Cas9, NEB) were co-injected into the cytoplasm of one-cell-stage embryos.

Genome editing in F0 embryos was initially assessed using a T7 endonuclease I (T7E1) assay. Mosaic F0 founders were raised to adulthood and outcrossed with WT TL fish. F1 offspring were screened by bulk amplicon NGS, which identified several predicted frameshift alleles (Supplementary Fig. 1A). A founder carrying a 28-bp deletion, *eys* c.3482_3509del, p. (Thr1161ProfsTer109), was selected for establishment of the mutant line. The F1 carrier was further outcrossed to WT TL fish to generate the F2 generation, thereby reducing the likelihood of retaining potential CRISPR/Cas9 off-target variants. F2 carriers were subsequently intercrossed to generate homozygous F3 *eys*^⁻/⁻^ fish, and WT siblings from the same crosses were used as controls. Routine genotyping of subsequent generations was performed by PCR amplification of the *eys* target region followed by restriction-digest analysis. The 28-bp deletion was additionally confirmed by Sanger sequencing of cDNA (Supplementary Fig. 1B.). Potential CRISPR/Cas9 off-target sites were evaluated using the IDT CRISPR-Cas9 guide RNA design checker. The 30 highest-scoring predicted off-target sites were examined, of which four were located within coding sequences. These four coding-region sites were PCR-amplified (Supplementary Table 1) and analyzed by Sanger sequencing, and no unintended sequence alterations were detected.

Zebrafish breeding and embryo maintenance were performed according to Mass Eye and Ear Zebrafish Core Facility standard procedures and IACUC-approved protocols. Zebrafish were housed under a light/darkness (14h/10h) cycle, except for the constant light vs. darkness rearing of zebrafish larvae, where the fertilized eggs were placed either under a constant 2900lux light or in constant darkness with daily embryo health checkups for 6 days.

### Visual-Motor Response and Acoustically Evoked Behavior Response

A combined VMR and AEBR assay (Supplementary Fig. 1E) was used to assess visual responsiveness and general sensorimotor function, respectively [15,32,33]. The combined paradigm helped distinguish potential visual impairments from broader sensorimotor deficits.

Larvae at 5–6 dpf were tested using the ZebraLab behavioral tracking system (ViewPoint Life Sciences, Lyon, France). Larvae with normal external morphology and an inflated swim bladder were selected, excluding individuals with body deformities or other severe external phenotypes. Individual larvae were placed in separate wells of a 96-well plate. Larvae in different genotypes were tested concurrently, with genotypes distributed among alternating wells on each plate to minimize interassay variability. Plates were positioned in a ZebraBox recording chamber isolated from external vibration and light.

The assay began with a 25-min AEBR phase under constant illumination. Larvae were acclimated for 10 min before receiving three 200-Hz vibrational stimuli, each lasting 500 ms and separated by 5-min intervals. The VMR assay immediately followed the AEBR phase. Larvae were dark-adapted for 40 min before undergoing three consecutive cycles of light onset (Light-On) and light offset (Light-Off), with each light and dark phase lasting 30 min[15]. All light transitions were instantaneous, not fading. Locomotor activity was recorded continuously using an infrared camera operating at 30 frames/s under 850-nm infrared illumination. Movement detection and data acquisition were performed using ZebraLab software (version 5.15.0.40), with the sensitivity, burst detection, and freezing detection thresholds set to 50, 2000, and 500, respectively. All the functional tests were performed between 10 a.m. and 3 p.m.

### Statistical Analysis of Zebrafish Functional Data

For the combined AEBR and VMR analysis, activity summarization and subsequent statistical analyses were performed using a customized analytical pipeline developed using R software (version 3.5.0; http://www.r-project.org/) building on previous analytical methods [15,34]. For each larva, locomotor activity was expressed as the fraction of the 30 recorded frames within each 1-s interval that showed movement. Recording and well identifiers were linked to genotype annotations, and timestamps were annotated with stimulus type, time relative to each light transition, and cycle number. Group activity profiles were summarized separately for Light-On and Light-Off transitions, both for individual cycles and across repeated transitions of the same type. This workflow standardized activity quantification and stimulus alignment across recordings. The statistical analysis part of our analytical pipeline script is accessible in a GitHub repository: https://github.com/rongshisong/zebrafish_VMR_analysis.

Differences between experimental and control groups in mean activity at acoustic-stimulus onset and during the first second after each light transition were evaluated using Tukey’s honestly significant difference (HSD) procedure. P values ≤0.05 were considered statistically significant.

### Light and dark adaptation

Juvenile WT and *eys*^⁻/⁻^ zebrafish at 65 dpf were dark-adapted overnight. The following day, fish assigned to the light-adapted condition were exposed to room illumination (90 lux) for 30 min, whereas dark-adapted fish were maintained in complete darkness. Following the 30-min light exposure, light-adapted fish were immediately euthanized and transferred into fixative. Dark-adapted fish were euthanized in darkness, with dim red light used briefly only during transfer into fixative, and samples were subsequently maintained in darkness throughout fixation to minimize light exposure. Following fixation, eyes were processed for histological and immunofluorescence analyses. Retinal sections were analyzed for retinomotor responses and the subcellular localization of Gnat2 and Gnb3b.

### RT-PCR analysis of eys

Total RNA was extracted from pools of 20 WT or *eys*^⁻/⁻^ larvae at 5 dpf using the Quick-RNA Miniprep Kit (Zymo Research, R1054) according to the manufacturer’s instructions. cDNA was synthesized from 500 ng of total RNA using SuperScript II Reverse Transcriptase (Invitrogen). For characterization of the eys transcript, RT-PCR products were generated and analyzed by Sanger sequencing. To assess eys transcript levels, RT-qPCR was performed using primer pairs targeting exons 24–25 and 33–34, both located downstream of the CRISPR/Cas9 target site, on a QuantStudio 3 Real-Time PCR System. β-actin was used as the reference gene, and reactions were performed in technical triplicate. Relative *eys* expression was calculated using the 2^−ΔΔCt^ method, with WT expression normalized to 1. Primer sequences are provided in (Supplementary Table 1). One pooled biological sample comprising 20 larvae was analyzed per genotype; therefore, RT-qPCR data were considered descriptive and no inferential statistical test was performed.

### Immunofluorescence

Whole larvae (immature stages) or whole heads (adult zebrafish) were fixed in 4% paraformaldehyde for 20 min, cryoprotected in 30% sucrose overnight, embedded in OCT, frozen and cryosectioned along the dorsoventral axis at 20 µm thickness. Sections were washed three times for 5 min in phosphate-buffered saline containing 0.1% Tween-20 (PBS-T) and permeabilized in PBS-T supplemented with 0.5% Triton X-100 for 60 min at room temperature. Blocking was performed for 60 min in PBS containing 10% goat serum and 0.25% Triton X-100. Primary antibodies (Supplementary Table 2) were applied overnight at 4°C. After washing in PBS containing 0.1% Triton X-100, sections were incubated with the appropriate Alexa Fluor 488-, 555-, or 647-conjugated donkey anti-rabbit or donkey anti-mouse secondary antibodies (Invitrogen; 1:1000) (Supplementary Table 2) for 1 h at room temperature. Fluorescein- or Cy5-conjugated peanut agglutinin (PNA; Vector Laboratories; 1:1000) was used for cone photoreceptor labeling. Nuclei were counterstained with DAPI, and sections were mounted using Fluoromount-G (Electron Microscopy Sciences, Cat. #17984-25). Fluorescence imaging was performed using a Zeiss epifluorescence microscope and a Leica SP8 confocal microscope.

### Sequential immunofluorescence staining

For Prph2/Gnat2 and Prph2/Gnb3b co-staining, all primary antibodies were raised in rabbit and were therefore applied sequentially. Sections were incubated with Prph2 (1:300) overnight at 4°C, followed by donkey anti-rabbit Alexa Fluor 568/594 for 1h at RT. After washing, sections were incubated with unconjugated goat anti-rabbit Fab fragments (Jackson ImmunoResearch, 111-007-003; RRID: AB_2337925) for 45 min at RT to block the first antibody complex. Gnat2 (1:400) or Gnb3 (1:300) was then applied overnight at 4°C and detected with donkey anti-rabbit Alexa Fluor 488. Specificity was verified using second-primary omission and single-primary controls.

### Histological staining and retinal morphometry

For hematoxylin and eosin (H&E) staining, retinal cryosections were rehydrated, stained with hematoxylin, differentiated and blued, and counterstained with eosin using standard histological procedures. Sections were subsequently dehydrated through graded ethanol solutions, cleared in xylene, and coverslipped using a permanent mounting medium.

For glycol methacrylate (GMA) embedding, fixed zebrafish samples were dehydrated through a graded ethanol series, infiltrated with Technovit 7100 resin (Kulzer, Germany) according to the manufacturer’s instructions, and embedded in resin molds. Following polymerization, samples were sectioned at 3 µm thickness using a Leica Nanocut-R microtome (Leica Biosystems, Buffalo Grove, IL, USA) equipped with glass knives. Sections were floated on distilled water, collected onto Superfrost glass slides, and dried on a slide warmer. Sections were stained with filtered 1% (w/v) aqueous toluidine blue in 1% (w/v) sodium borate for 10 min at room temperature, rinsed with distilled water, and dried. Slides were mounted with Permount mounting medium and glass coverslips using an automated Leica CV5030 coverslipper (Leica Biosystems).

Both H&E- and toluidine blue-stained sections were imaged using a Hamamatsu NanoZoomer digital slide scanner with a 20× objective. Digital images were exported using the scanner software and analyzed in Fiji (ImageJ, NIH). Qualitative assessment of retinal architecture was performed on histological sections, whereas quantitative retinal morphometric measurements, including retinal layer thickness, were performed exclusively on toluidine blue-stained GMA sections.

### Retinal morphometric analysis

At 20 dpf, photoreceptor nuclei were quantified in the dorsal ONL of histological retinal sections from WT (*n =* 4) and *eys*^⁻/⁻^ (*n =* 5) zebrafish. We counted nuclei along the measured ONL segment and normalized them to the corresponding ONL length, expressing density as nuclei per 100 µm of ONL. Individual fish were considered biological replicates. Differences between genotypes were assessed using an unpaired two-tailed Welch’s t-test.

Retinal layer thickness was quantified in histological sections from WT (*n =* 3) and *eys*^⁻/⁻^ (*n* = 5) zebrafish at 60 dpf. Sections containing the optic nerve head were selected to ensure consistent anatomical positioning between samples. Measurements were performed at 100, 300, and 900 µm from the optic nerve head in both the dorsal and ventral retina, as illustrated in Fig. 2C. At each position, retinal layer thickness was measured perpendicular to the retinal surface. The ONL and other retinal layers indicated in Fig. 2C and Supplementary Fig. 2B were quantified separately. Individual fish were considered biological replicates. Retinal layer thickness was compared between genotypes at the six predefined retinal positions using unpaired two-tailed Welch’s t-tests. Within each retinal layer, P values from the six positional comparisons were adjusted for multiple comparisons using the Holm method, with adjusted P < 0.05 considered statistically significant.

### Cone photoreceptor quantification

Cone photoreceptors were quantified from immunostained retinal cryosections using Fiji (ImageJ, NIH). Quantification was restricted to the dorsal-central retina, where morphometric analysis revealed the greatest structural abnormalities in *eys*^⁻/⁻^ fish. Only intact retinal regions free of sectioning artifacts were included in the analysis. The length of the analyzed retinal segment was measured using the segmented line tool in Fiji. UV cones were identified by Prph2 immunostaining based on their characteristic position within the photoreceptor layer and manually counted using the Cell Counter plugin. Blue cones were quantified using anti-Opn1sw2 immunostaining, and red/green double cones were identified and counted following peanut agglutinin (PNA) labeling. Cone density was expressed as the number of cells per 100 µm of retinal length to account for differences in retinal size between samples. All cell counts were performed manually in a masked manner.

### Transmission electron microscopy

For TEM zebrafish samples were immersion-fixed in ½ Karnovsky’s fixative [35] in 0.1 M sodium cacodylate buffer (pH 7.4), post-fixed in 2% osmium tetroxide and 1% potassium ferricyanide, and en bloc stained with 1% aqueous uranyl acetate. Samples were dehydrated through a graded ethanol series, transitioned in propylene oxide, and embedded in tEPON812 epoxy resin using an automated tissue processor. Semithin sections (1 µm) were stained with toluidine blue to identify regions of interest, followed by ultrathin sectioning (80 nm). Sections were contrasted with uranyl acetate and Sato’s lead stain [36] and imaged using an FEI Tecnai G2 Spirit transmission electron microscope at 80 kV.

### Quantification of ultrastructural photoreceptor outer-segment abnormalities

Cone photoreceptor outer segment morphology was evaluated in TEM images from WT and *eys*^⁻/⁻^ zebrafish at 8 dpf. Eight eyes from four fish per genotype were analyzed. TEM images were independently scored by three investigators blinded to genotype. Cone outer segments were classified into three categories according to the severity of ultrastructural abnormalities: no defect, moderate, or severe, based on the extent of vesiculation, membrane abnormalities, disc disorganization, and overall disruption of outer-segment architecture (Fig. 3G).

Each investigator independently determined whether partially visible cone outer segments contained sufficient structural information for classification; consequently, the total number of cones evaluated varied among investigators. For each fish, the proportion of moderate-to-severe cones was calculated independently by each investigator as the number of cones classified as moderate or severe divided by the total number of cones scored. The three investigator-derived proportions were then averaged to generate a single value for each fish, with individual fish treated as biological replicates (*n* = 4 per genotype). Differences between WT and *eys*^⁻/⁻^ fish were assessed using an exact two-sided Mann–Whitney test, with p < 0.05 considered statistically significant.

### Use of Generative AI

During the preparation of this manuscript, the authors used ChatGPT (OpenAI) and Claude (Anthropic) to assist with language editing, improving clarity and organization, and refining the presentation of scientific results and figure legends. The authors critically reviewed and edited the AI-assisted content and take full responsibility for the accuracy, integrity, and final content of the manuscript.

## Author Contributions

E.G.-B. and K.M.B. conceptualized the study and acquired funding. E.G.-B. performed the majority of the experiments, analyzed and interpreted the data, conducted statistical analyses, prepared the figures, and wrote the original manuscript. A.L. was responsible for zebrafish husbandry, sgRNA microinjections, genotyping, visual motor response (VMR) assays, and masked cell counting. S.R. contributed to VMR data analysis. C.P. and E.H. assisted with laboratory experiments, data analysis, masked cell counting, and statistical analyses. K.M.B. supervised the project, oversaw the experimental work, and contributed to manuscript writing and revision. E.G.-B. and K.M.B. revised and edited the manuscript. All authors reviewed and approved the final manuscript.

## Data Availability

The data supporting the findings of this study are available within the article and its Supplementary Information. Additional datasets generated and analyzed during the current study are available from the corresponding author upon reasonable request.

## Acknowledgements

Figures were created using https://BioRender.com

## Abbreviations

Abbreviation: Definition
A.U.: Arbitrary units
bp: Base pair
cDNA: Complementary DNA
CC: Connecting cilium
CRISPR: Clustered Regularly Interspaced Short Palindromic Repeats
dpf: Days post fertilization
EGF: Epidermal growth factor
EGF-like: Epidermal growth factor-like domain
EYS: Eyes shut homolog
gDNA: Genomic DNA
GCL: Ganglion cell layer
Gnb3b: Cone transducin β-subunit b
Gnat2: Cone transducin α-subunit
Grk7: G protein-coupled receptor kinase 7
H&E: Hematoxylin and eosin
IF: Immunofluorescence
INL: Inner nuclear layer
IPL: Inner plexiform layer
IRD: Inherited retinal degeneration
IS: Inner segment
Laminin G: Laminin G-like domain
NGS: Next-generation sequencing
NMD: Nonsense-mediated decay
ONL: Outer nuclear layer
OPL: Outer plexiform layer
OS: Outer segment
PBS: Phosphate-buffered saline
PBS-T: Phosphate-buffered saline containing Tween-20
PFA: Paraformaldehyde
PNA: Peanut agglutinin
PRL: Photoreceptor layer
PRPH2: Peripherin-2
qPCR: Quantitative polymerase chain reaction
RP: Retinitis pigmentosa
RT-qPCR: Reverse transcription quantitative polymerase chain reaction
SEM: Standard error of the mean
SWS2: Short wavelength-sensitive opsin 2 (blue cone opsin)
TEM: Transmission electron microscopy
VMR: Visual motor response
WT: Wild-type

