## Supplementray material for "Modeling *EYS*-Associated Retinal Degeneration in Zebrafish"

**Supplementary material**

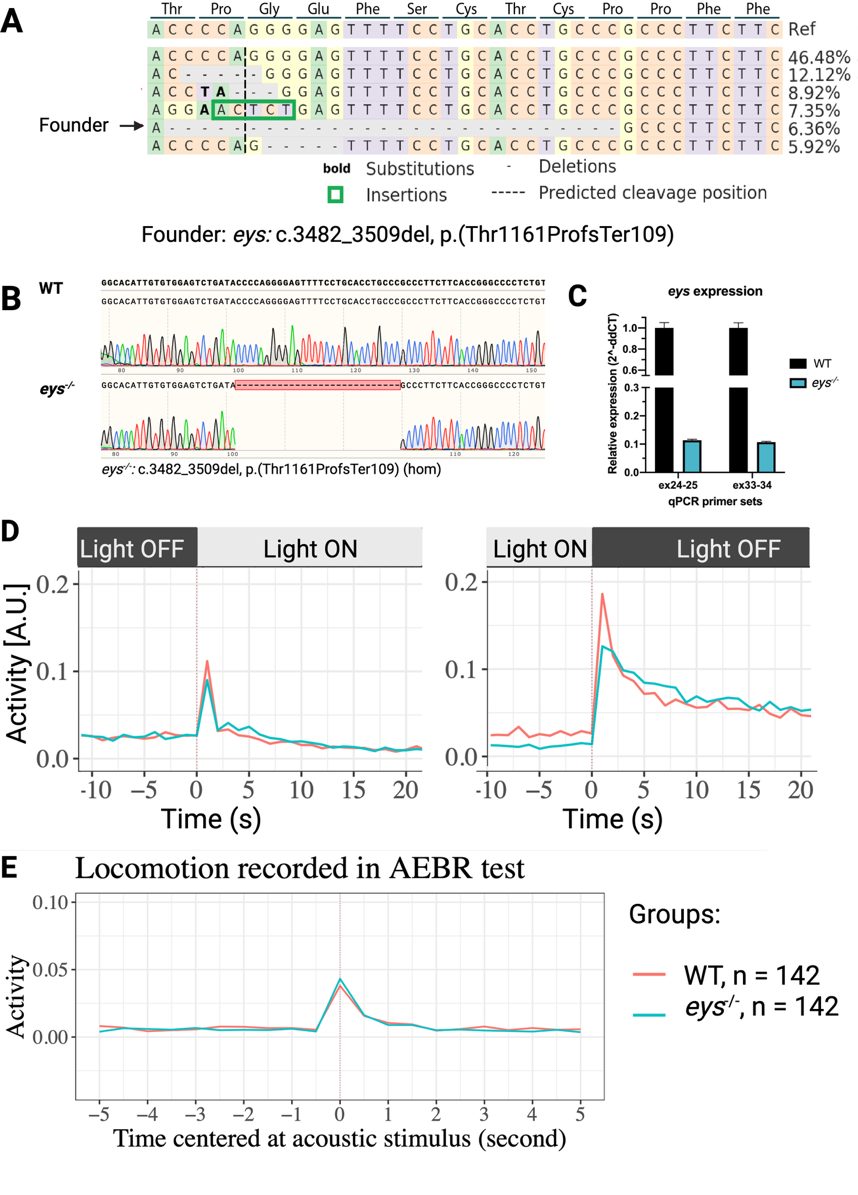

**Supplementary Figure 1. Generation and functional characterization of the *eys*^⁻/⁻^ zebrafish line. (A)** NGS analysis of pooled CRISPR/Cas9-edited F1 fish showing the targeted eys allele. **(B)** Sanger sequencing traces of RT-PCR products confirming the 28-bp deletion in the eys transcript. **(C)** Quantitative PCR (qPCR) analysis using primer pairs spanning exon 24–25 and exon 33–34 shows a reduction of the *eys* transcript levels in *eys*^⁻/⁻^ larvae compared with WT controls (three technical replicates from a pool of twenty larvae). Transcript abundance was normalized to the housekeeping gene: *β-actin*. **(D)** Visual motor response (VMR) activity of WT and eys^⁻/⁻^ larvae at 5 dpf following abrupt light-on and light-off transitions. eys^⁻/⁻^ larvae exhibited significantly reduced responses to both light-on and light-off stimuli compared with WT controls (*P =* 0.0048 and 6.73 × 10⁻⁹, respectively), whereas baseline and sustained locomotor activity were largely preserved. **(E)** Acoustically Evoked Behavior Response (AEBR) activity of WT and eys^⁻/⁻^ larvae at 5 dpf. WT and eys^⁻/⁻^ larvae exhibited similar responses to acoustical stimuli and baseline and sustained locomotor activity were largely preserved.

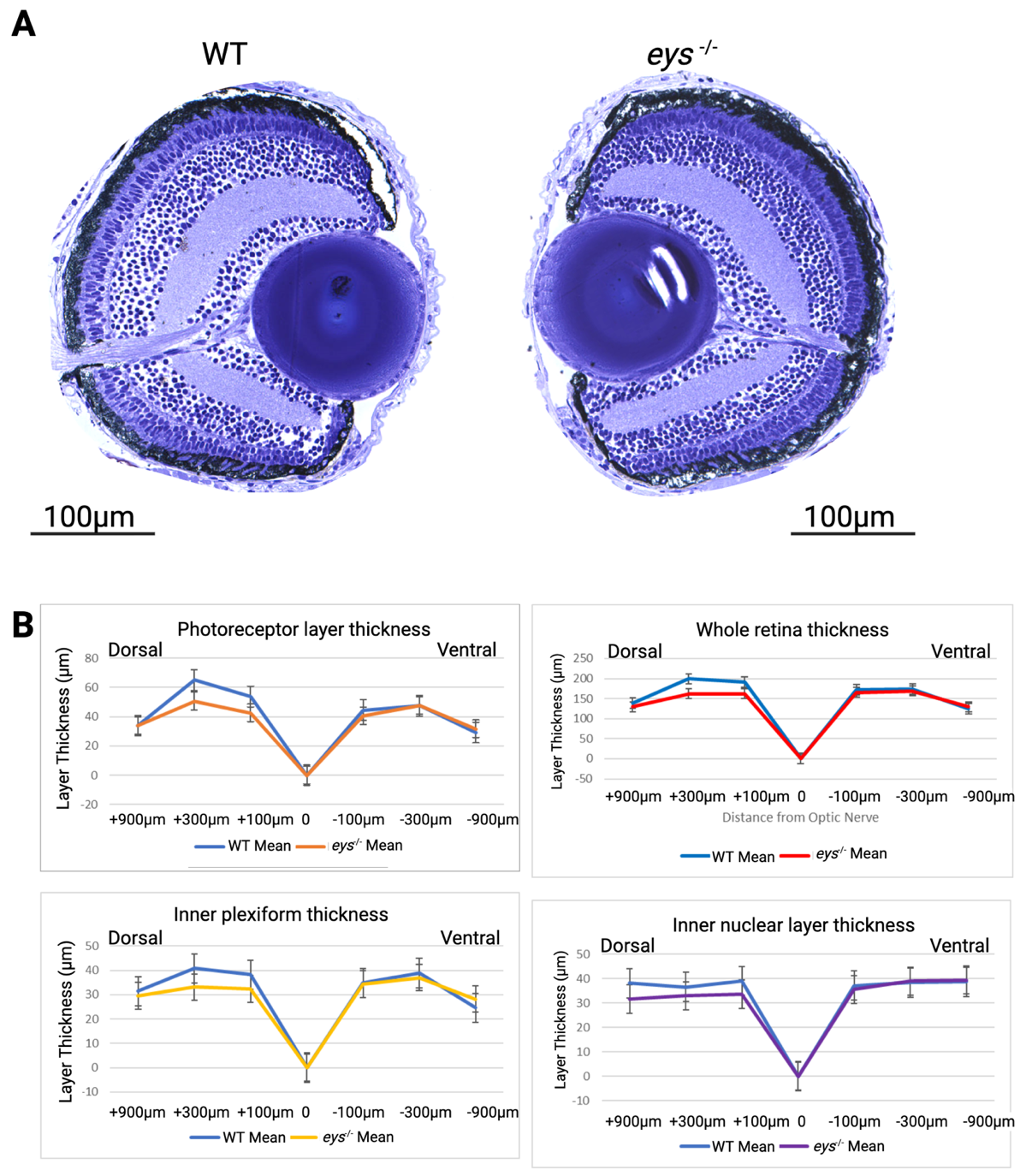

**Supplementary Figure 2. Retinal morphology and morphometric analysis of eys^⁻/⁻^ zebrafish.**
**(A)** Representative histological sections of WT and eys^⁻/⁻^ zebrafish retinas at 8 dpf showing no overt differences in retinal lamination or overall morphology between genotypes. **(B)** Quantitative morphometric analysis of retinal layer thickness at 60 dpf. No significant genotype-dependent differences were detected in total retinal, photoreceptor layer, INL, or IPL thickness at the measured retinal positions (all Holm-adjusted P > 0.05).

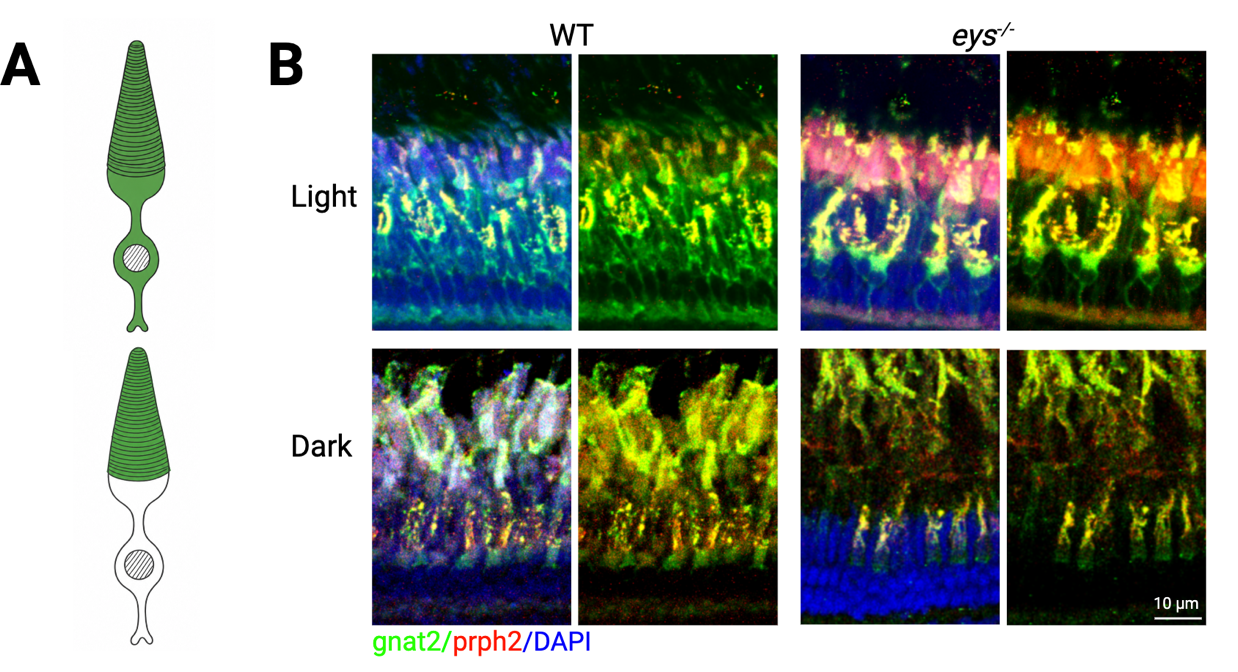

**Supplementary Figure 3.** (A) Schematic representation of light-dependent localization of cone transducin. In light-adapted retinas (top), cone transducin is distributed throughout the photoreceptor, including the outer segment, cell body, and pedicle, whereas in dark-adapted retinas (bottom) it accumulates predominantly in the outer segments. (B) Representative immunofluorescence images of WT and eys^-/-^ zebrafish retinas stained for the cone transducin subunit Gnat2 following light and dark adaptation. In WT retinas, Gnat2 exhibited light-dependent localization, being distributed throughout the photoreceptor in the light and accumulating in the outer segments in the dark. In eys^-/-^ retinas, the distribution of Gnat2 was similar to WT in light and dark conditions.

**Supplementary Table 1.** Primer sequences used for RT-qPCR and CRISPR/Cas9 off-target validation.

| **Application** | **Target** | **Region / locus** | **Primer** | **Sequence (5′→3′)** |
| --- | --- | --- | --- | --- |
| RT-qPCR | *eys* | Exons 24–25 | eys_qPCR_ex24F | GATCACTGCGAGAGAAACAC |
| RT-qPCR | *eys* | Exons 24–25 | eys_qPCR_ex25R | CTCACACTGACAGCTGAATG |
| RT-qPCR | *eys* | Exons 33–34 | eys_qPCR_ex33F | ATAAGCTCAGAAGATTCCACATG |
| RT-qPCR | *eys* | Exons 33–34 | eys_qPCR_ex34R | ATGTGTGGAGCTTGTTGGTG |
| RT-qPCR | β-actin | Reference gene | qPCR-zfbAct-F1 | GTAACCCATTCTCTTAAGTCGAC |
| RT-qPCR | β-actin | Reference gene | qPCR-zfbAct-R1 | GAATCCGGCTTTGCACATAC |
| Off-target validation | *FNTA* (ZF_EYS_off1) | 14:−3519942 | ZF_EYS_off1-F | GGCAGTCTCCTCTGGGC |
| Off-target validation | *FNTA* (ZF_EYS_off1) | 14:−3519942 | ZF_EYS_off1-R | CCTGCAGAAGACCATTACTC |
| Off-target validation | *SI:CH73-140J24.4* (ZF_EYS_off2) | 2:+1410250 | ZF_EYS_off2-F | GCCCTCCTGACAGGTGTAC |
| Off-target validation | *SI:CH73-140J24.4* (ZF_EYS_off2) | 2:+1410250 | ZF_EYS_off2-R | GAACATGCAAACTCCACACAG |
| Off-target validation | *LOC101882775* (ZF_EYS_off3) | 24:−40740378 | ZF_EYS_off3-F | GAGACAATCGAACTTGGGTG |
| Off-target validation | *LOC101882775* (ZF_EYS_off3) | 24:−40740378 | ZF_EYS_off3-R | CTTGAAGAGGAGTGCATGTTC |
| Off-target validation | *LOC568792* (ZF_EYS_off4) | 16:+1105661 | ZF_EYS_off4-F | CTGTATATCGTCACATTTGCCAG |
| Off-target validation | *LOC568792* (ZF_EYS_off4) | 16:+1105661 | ZF_EYS_off4-R | CTCACATTCATGGCTTTTACAAAAC |

**Supplementary Table 2. Primary antibodies, secondary antibodies, and fluorescent probes used for immunofluorescence.**

| Target / reagent | Supplier | Catalog no./Identifier | Host species | Fluorophore | Dilution / concentration |
| --- | --- | --- | --- | --- | --- |
| Eys | Novus Biologicals | NBP1-90038 | Rabbit | — | 1:300 |
| Rhodopsin (Rho) | Millipore | MABN15 (4D2) | Mouse | — | 1:300 |
| Peripherin-2 (Prph2) | Proteintech | 18109-1-AP | Rabbit | — | 1:300 |
| Opn1sw2 | Abcepta | AZB21565b | Rabbit | — | 1:300 |
| Opn1mw2 | Abcepta | AP21236c | Rabbit | — | 1:300 |
| Opn1sw1 | Abcepta | AP21179a | Rabbit | — | 1:300 |
| Gnb3 | Proteintech | 10081-1-AP | Rabbit | — | 1:300 |
| Gnat2 | MBL | PM075 | Rabbit | — | 1:400 |
| Donkey anti-rabbit IgG (H+L) | Invitrogen | A-21206 | Donkey | Alexa Fluor 488 | 1:1000 |
| Donkey anti-rabbit IgG (H+L) | Invitrogen | A-31572 | Donkey | Alexa Fluor 555 | 1:1000 |
| Donkey anti-rabbit IgG (H+L) | Invitrogen | A-31573 | Donkey | Alexa Fluor 647 | 1:1000 |
| Donkey anti-mouse IgG (H+L) | Invitrogen | A-21202 | Donkey | Alexa Fluor 488 | 1:1000 |
| Donkey anti-mouse IgG (H+L) | Invitrogen | A-31570 | Donkey | Alexa Fluor 555 | 1:1000 |
| Donkey anti-mouse IgG (H+L) | Invitrogen | A-31571 | Donkey | Alexa Fluor 647 | 1:1000 |
| Goat anti-rabbit IgG (H+L) Fab fragment | Jackson ImmunoResearch | 111-007-003; RRID: AB_2337925 | Goat | — | 40 µg/mL |
| Peanut agglutinin (PNA) | Vector Laboratories | FL-1071 | — | Fluorescein | 1:1000 |
| Peanut agglutinin (PNA) | Vector Laboratories | CL-1075-1† | — | Cy5 | 1:1000 |
